# DNA Methylation Signatures of Substance Use in People with HIV: A Cross-Cohort Analysis

**DOI:** 10.64898/2026.11.28.769865

**Authors:** Jiyao Zhang, Samantha N. Gonzales, Stephanie Gu, Jingwei Gu, Jin Jin, Marianna Baum, Xuexia Wang

## Abstract

Tobacco smoking and cocaine use are common among people living with HIV, and both are associated with changes in blood DNA methylation (DNAm). Since cocaine users smoke more often than non-users, cocaine-associated DNAm signals may partly reflect smoking, and it is unclear whether substance-associated DNAm differences replicate across independent cohorts or depend on HIV status. In this work, we conducted epigenome-wide association studies (EWAS) in two independent cohorts and looked up the significant CpGs of each in the other. In 529 HIV-positive men from the Veterans Aging Cohort Study (GSE117860, Illumina EPIC v1), adjusting for age, race and estimated cell-type proportions, 61 of 384,677 CpGs were associated with current smoking at the Bonferroni threshold (genomic inflation *λ* = 1.09), including 31 of the 49 CpGs previously reported in the same samples and cg05575921 in *AHRR*(*p* = 1.1 × 10^−46^). In the Miami Adult Studies on HIV (MASH) cohort (*n* = 30, Illumina EPIC v2, HIV × cocaine 2 × 2 design), 4 CpGs were associated with group at the Bonferroni threshold. Of the 58 smoking CpGs measured in MASH, three differed between cocaine users and non-users among HIV-positive participants at FDR <0.1 (cg02657160 in CPOX, cg06177555 in SPN and cg18754985 in CLDND1; p=0.0012−−0.0034), each in the same direction as in smokers, whereas none did among HIV-negative participants (minimum FDR = 0.386). Conversely, the two MASH CpGs measured in GSE117860 were not associated with smoking. Using publicly available bronchial epithelium RNA-seq data from PLWH (GSE318533; 12 current smokers, 17 never-smokers), we additionally assessed whether any of the genes associated with these markers were differentially expressed between smokers and non-smokers in an HIV positive cohort. None of the 3 annotated genes was differentially expressed (CPOX log2FC = −0.07, *FDR* = .65; CLDND1 log2FC = 0.28, *FDR* = .15; SPN21 log2FC = 0.76, *FDR* = .31), whereas GPR15, which lies near CPOX and carries one of the 61 smoking CpGs, was strongly up-regulated in smokers (log2FC = 6.20, *FDR* = 8.4 × 10^−05^). These findings suggest that cocaine-associated DNAm differences at smoking CpGs occur mainly in HIV-positive individuals, consistent with confounding by co-occurring smoking or with an HIV-dependent effect, and are not necessarily consistent with downstream changes in gene expression.

## 1 Introduction

Substance use is common among persons living with human immunodeficiency virus (HIV) infection: in a multisite U.S. cohort of HIV care enrollees, nearly half met criteria for a substance use disorder [Hartzler et al., 2017]. Substance use in this population is associated with lower adherence to antiretroviral therapy (ART), poorer viral control, and higher mortality [Lucas et al., 2006, Cofrancesco Jr et al., 2008]. Previous studies have further demonstrated that substance use accelerates HIV disease progression [Baum et al., 2009, Cook et al., 2008]. Tobacco and cocaine are of particular concern. Smoking is far more prevalent among persons with HIV than in the general population and, in settings with well-organized HIV care, accounts for more life-years lost than HIV itself [Helleberg et al., 2013]. Cocaine use, particularly crack cocaine, has been linked to faster CD4^+^ T-cell decline, higher viral load, and increased mortality, partly independent of ART use [Baum et al., 2009, Cook et al., 2008].

Despite these findings, the biological mechanisms through which substance use worsens HIV outcomes remain incompletely understood. DNA methylation (DNAm) is an epigenetic mechanism that responds to environmental exposures such as smoking [Joehanes et al., 2016], alcohol consumption [Liu et al., 2018], and drug misuse [Nestler, 2014], and it has been implicated in diseases including cancer [Baylin and Jones, 2011] and cardiovascular disease [Agha et al., 2019]. Environmental exposures such as substance use or toxicants can directly or indirectly alter the expression and activity of DNA methyltransferases, inducing global or site-specific DNAm changes that may in turn contribute to disease [Feil and Fraga, 2012, Martin and Fry, 2018]. HIV infection is itself accompanied by widespread DNAm alterations [Zhang et al., 2016], and DNAm has accordingly been proposed as one biological pathway through which substance use affects HIV outcomes. In the Veterans Aging Cohort Study (VACS), Zhang et al. [2018] identified smoking-associated CpGs that predict HIV prognosis and mortality, and Shu et al. [2020a] reported that DNAm mediates part of the effect of persistent cocaine use on HIV severity, with candidate mediator CpGs in antiviral-response genes. Cheng et al. [2023] subsequently mapped *cis*-meQTLs for cocaine-associated CpGs in the same cohort. However, because these findings come largely from a single cohort of HIV-positive individuals, it remains unclear whether substance-associated DNAm signals replicate in independent populations and whether they are specific to HIV infection.

In this study, we conducted a cross-cohort comparison to identify smoking-associated DNA methylation sites and test whether they are also associated with cocaine use, within and across HIV strata. We first conducted an epigenome-wide association study (EWAS) on a public dataset of HIV-positive individuals, identifying 61 CpG sites significantly associated with smoking. We then leveraged the Miami Adult Studies on HIV (MASH) study, an independent cohort whose design crosses HIV status with cocaine use, which allows cocaine-associated DNAm to be studied both within and across HIV strata. Three of the smoking-associated CpGs were also differentially methylated between cocaine users and non-users in the HIV-positive group (FDR < 0.1), whereas no such association was observed in the HIV-negative group, suggesting that the cocaine–DNAm relationship at these loci may depend on HIV status or reflect co-occurring smoking. Finally, to determine whether methylation differences at these loci are accompanied by downstream changes in gene expression, we examined transciption levels of key annotated genes (CPOX, SPN, and CLDND1, GPR15) in a public RNA-seq dataset of bronchial brushings from people with HIV who currently smoke or have never smoked [Lee et al., 2026]. GPR15 was included because its smoking methylation marker, cg19859270, lies about 60 kb from cg02657160 in CPOX and the two signals have not been statistically separated [Tsaprouni et al., 2014, Gao et al., 2017].

## 2 Results

We conducted epigenome-wide association studies (EWAS) in two independent cohorts of people living with HIV, each targeting a different substance. Cohort 1 is a publicly available VACS dataset (GSE117860, *N* = 529, all HIV-positive), in which we analyzed tobacco smoking in HIV positive population. Cohort 2 is a in-house dataset from Miami Adult Studies on HIV (MASH, *N* = 30), whose design crosses HIV status with cocaine use. We then looked up the CpGs that were significant in each EWAS in the other cohort. Although the two cohorts are independent and were analysed for different exposures, several smoking-associated CpGs from cohort 1 were also associated with cocaine use in cohort 2, in the same direction as for smoking. We then examined expression of the genes at theses loci in a third, public dataset (GSE318533, N = 29, all HIV-positive), comprising bronchial epithelium RNA-seq from current smokers and never-smokers. Demographic and clinical characteristics of the two cohorts are presented in Table 1.

**Table 1:** Characteristics of the study participants.

|  | Cohort 1: GSE117860 |  | Cohort 2: MASH |  |  |  |  |
|  | Smokers<br>*N* = 309 | Non-smokers<br>*N* = 220 | HIV<sup>−</sup>/Coc<sup>−</sup><br>*N* = 5 | HIV<sup>−</sup>/Coc<sup>+</sup><br>*N* = 8 | HIV<sup>+</sup>/Coc<sup>−</sup><br>*N* = 9 | HIV<sup>+</sup>/Coc<sup>+</sup><br>*N* = 8 | Overall<br>*N* = 30 |
|---|---|---|---|---|---|---|---|
| HIV-positive | 309 (100%) | 220 (100%) | 0 (0%) | 0 (0%) | 9 (100%) | 8 (100%) | 17 (57%) |
| Cocaine use | Not collected |  | 0 (0%) | 8 (100%) | 0 (0%) | 8 (100%) | 16 (53%) |
| Current smoking | 309 (100%) | 0 (0%) | Not collected |  |  |  |  |
| Age, years | 48.0<br>(44.0, 52.0) | 48.0<br>(42.0, 55.0) | 56.2<br>(54.3, 60.0) | 59.1<br>(55.9, 61.4) | 57.4<br>(55.1, 58.8) | 54.8<br>(52.0, 57.5) | 56.3<br>(54.2, 59.6) |
| *Race* |  |  |  |  |  |  |  |
| Black/African American | 33 (10.7%) | 15 (6.8%) | 5 (100%) | 8 (100%) | 9 (100%) | 8 (100%) | 30 (100%) |
| White | 244 (79.0%) | 182 (82.7%) | 0 (0%) | 0 (0%) | 0 (0%) | 0 (0%) | 0 (0%) |
| Other | 32 (10.4%) | 23 (10.5%) | 0 (0%) | 0 (0%) | 0 (0%) | 0 (0%) | 0 (0%) |
| *HIV-related (HIV-positive participants only)* |  |  |  |  |  |  |  |
| ART adherent<sup>a</sup> | 215 (70.5%) | 183 (84.3%) | – | – | Not collected |  |  |
| Viral load, log<sub>10</sub><sup>b</sup> | 2.82 ± 1.26 | 2.55 ± 1.20 | – | – | All suppressed |  |  |

### 2.1 DNA methylation in WBCs associated with smoking status

Cohort 1 comprises white-blood-cell (WBC) DNA from 529 HIV-positive male participants of the VACS (smokers = 309; non-smokers = 220), profiled on the Illumina Infinium MethylationEPIC v1 array. All 529 samples passed quality control, and 384,677 CpGs were retained for analysis (**Method**). After adjustment for age, race, and five estimated cell-type proportions, 61 CpGs were differentially methylated between smokers and non-smokers at the Bonferroni threshold (*p <* 1.3 × 10^−7^, **Supplementary Table 1**).

To verify our pipeline, we compared the 61 significant CpGs with the 49 CpGs that reached epigenome-wide significance in the same 529 samples in the original replication analysis [Zhang et al., 2018]. Of the 49 published CpGs, 48 were present in our analysed set, with 31 (63%) significant in our analysis, and the remaining 17 (35%) were nominally significant (*p <* 0.05). The strongest associations were reproduced closely, e.g., cg05575921 in *AHRR* (*t* = −15.90, *p* = 1.1 × 10^−46^; published *t* = −14.9, *p* = 1.4×10^−40^), cg01940273 (*t* = −13.03, *p* = 9.1×10^−34^; published *t* = −13.0) and cg21566642 (*t* = −11.74, *p* = 2.3 × 10^−28^; published *t* = −13.8), the latter two at 2q37.1. The original analysis adjusted for additional covariates and used the dataset as a replicate set, which may account for part of this difference.

### 2.2 DNA methylation associated with cocaine usage

In cohort 2, which comprises of 17 HIV positive patients, 917,819 unique CpGs were analyzed (after quality control), and 4 reached Bonferroni significance in at least one of the three contrasts against HIV^−^/cocaine^−^. Two of these four are measured in cohort 1. Of the 61 GSE117860 smoking CpGs, 58 are measured in MASH (**Supplementary Table 2**).

**Table 2:** Smoking CpGs associated with cocaine use in HIV-positive individuals.

|  |  | Smoking (HIV<sup>+</sup>, cohort 1) |  | Cocaine (HIV<sup>+</sup>, cohort 2) |  |  | Cocaine (HIV<sup>−</sup>, cohort 2) |  |  |
| CpG | Gene | Δ*M* | *p* | Δ*M* | *p* | FDR | Δ*M* | *p* | FDR |
|---|---|---|---|---|---|---|---|---|---|
| cg02657160 | *CPOX* | −0.137 | 1.06 × 10<sup>−10</sup> | −0.491 | 0.0012 | 0.053 | −0.062 | 0.6958 | 0.995 |
| cg06177555 | *SPN* | 0.110 | 7.34 × 10<sup>−8</sup> | 0.491 | 0.0018 | 0.053 | −0.111 | 0.5112 | 0.995 |
| cg18754985 | *CLDND1* | −0.191 | 2.75 × 10<sup>−17</sup> | −0.553 | 0.0034 | 0.066 | −0.059 | 0.7705 | 0.995 |

### 2.3 Methylation effect preserved between smoking and cocaine usage

We next asked whether the smoking-associated CpGs identified in cohort 1 were also associated with cocaine use in cohort 2. Of the 61 Bonferroni-significant smoking CpGs, 58 were measured in cohort 2, and we compared cocaine users with non-users within each HIV stratum (**Methods**).

Among HIV^+^ participants, the cocaine associations at these CpGs largely mirrored the smoking associations. Of the 58 CpGs, 52 (89.7%) had the same direction of effect for cocaine use as for smoking, well above the 50% expected by chance (one-sided exact binomial test, *p* = 1.6 × 10^−10^). Ten CpGs were nominally associated with cocaine use (*p <* 0.05; 2.9 expected by chance; one-sided exact binomial test, *p* = 5.6 × 10^−4^), and all ten had the same direction of effect as smoking. Three of them remained significant at FDR *<* 0.1 (Table 2): cg02657160 in *CPOX* and cg18754985 in *CLDND1* had lower methylation in cocaine users (Δ*M* = −0.491 and −0.553; FDR = 0.053 and 0.066), and cg06177555 in *SPN* had higher methylation (Δ*M* = 0.491, FDR = 0.053). These directions matched the smoking effects in cohort 1 (Δ*M* = −0.137, −0.191 and 0.110, respectively), and the cocaine effects were larger in magnitude.

Among HIV^−^ participants, the overlap was much weaker. None of the 58 CpGs reached FDR *<* 0.1 (minimum FDR = 0.386), and none of the three CpGs highlighted above was associated with cocaine use (*p >* 0.5; Table 2). Only two CpGs were nominally associated (*p <* 0.05), close to the 2.9 expected by chance, and their concordance with smoking differed: cg03415545 (*ADH1C*) was hypomethylated in smokers but hypermethylated in cocaine users (Δ*M* = 0.242, *p* = 0.0093), whereas cg06803614 (*NT5C1A*) was hypomethylated in both (Δ*M* = −0.250, *p* = 0.013). Directional concordance was more modest than in the HIV-positive group: 36 of the 58 CpGs (62.1%) had the same direction of effect as smoking (one-sided exact binomial test, *p* = 0.043), compared with 52 (89.7%) in HIV^+^ participants. Thus, the overlap between smoking- and cocaine-associated methylation was much stronger in HIV^+^ than in HIV^−^ participants.

We next performed the reverse look-up, examining the CpGs that reached Bonferroni significance in cohort 2 (**Supplementary Table 2**). Of the four distinct CpGs, two (cg08287344 and cg12506373) were measured in cohort 1; the other two are on chromosome X and were not available. Neither CpG was associated with smoking (*p* = 0.725 and 0.540; **Supplementary Table 3**). Both had been identified by lower methylation in HIV^+^/cocaine^+^ than in HIV^−^/cocaine^−^ participants, but they differed within the HIV^+^ stratum. cg12506373 was also hypomethylated in HIV^+^ cocaine users (Δ*M* = −0.200, *p* = 0.0011), whereas cg08287344 did not differ by cocaine use (Δ*M* = −0.003, *p* = 0.98). Its signal instead tracked HIV status, with a similar decrease in HIV^+^/cocaine^−^ participants (Δ*M* = −0.910).

**Table 3:** Expression of the genes at the cocaine-associated smoking CpGs in bronchial epithelium of people with HIV (cohort 3, current smokers vs. never-smokers).

| Gene | CpG<sup>a</sup> | log<sub>2</sub>FC (95% CI) | *p* | FDR (4 genes) | FDR (genome) |
|---|---|---|---|---|---|
| *CPOX* | cg02657160 | −0.07 (−0.23, 0.10) | 0.40 | 0.40 | 0.65 |
| *SPN* | cg06177555 | 0.76 (−0.15, 1.66) | 0.098 | 0.13 | 0.31 |
| *CLDND1* | cg18754985 | 0.28 (0.04, 0.52) | 0.025 | 0.051 | 0.15 |
| *GPR15* | cg19859270 | 6.20 (4.40, 8.01) | 1.6 × 10<sup>−7</sup> | 6.3 × 10<sup>−7</sup> | 8.4 × 10<sup>−5</sup> |

<sup>a</sup> Smoking-associated CpG annotated to the gene in cohort 1. cg19859270 (*GPR15*) is one of the 61 smoking CpGs (Supplementary Table 1) and lies about 60 kb from cg02657160 (*CPOX*).
Models were adjusted for age, sex, sequencing flowcell and median TIN. Positive log<sub>2</sub>FC indicates higher expression in smokers.

### 2.4 Expression of *CPOX*, *SPN*, *CLDND1* and *GPR15* in the airway epithelium of smokers with HIV

Cohort 3 comprises bronchial brushings from 29 HIV-positive participants at baseline (current smokers = 12; never-smokers = 17) profiled by total RNA-seq [Lee et al., 2026]. After adjustment for age, sex, sequencing flowcell and RNA integrity (median TIN), 1,796 of 25,075 expressed genes were differentially expressed between smokers and never-smokers at genome-wide FDR *<* 0.05 (**Methods**). Established airway smoking genes [Spira et al., 2004] were strongly up-regulated in smokers, including *CYP1B1* (log_2_FC = 8.15, *p* = 3.7 × 10^−9^), *ALDH3A1* (4.23, *p* = 2.7 × 10^−14^), *NQO1* (2.22, *p* = 7.7 × 10^−11^) and *AHRR* (4.13, *p* = 1.1 × 10^−5^), which supports the accuracy of the exposure labels.

The genes annotated to the three cocaine-associated CpGs showed little or no difference in expression (Table 3). *CPOX* was not differentially expressed (log_2_FC = −0.07, 95% CI −0.23 to 0.10, *p* = 0.40); the confidence interval excludes a decrease of more than about 15% or an increase of more than about 7% in smokers. *CLDND1* was slightly higher in smokers (log_2_FC = 0.28, 95% CI 0.04 to 0.52, *p* = 0.025), but not after correction across the four genes (FDR = 0.051) or genome-wide (FDR = 0.15). *SPN* was not significantly different (log_2_FC = 0.76, *p* = 0.098). In contrast, *GPR15* was essentially absent in never-smokers but detectable in most smokers (log_2_FC = 6.20, 95% CI 4.40 to 8.01, *p* = 1.6 × 10^−7^, genome-wide FDR = 8.4 × 10^−5^).

Because *GPR15* and *SPN* are expressed mainly in leukocytes, and brushings contain variable numbers of immune cells, we refitted the model with an immune-cell score (mean log-CPM of *PTPRC*, *CD3E* and *CD2*) as an additional covariate. The *GPR15* association persisted (log_2_FC = 5.05, 95% CI 3.70 to 6.40, *p* = 3.7 × 10^−8^), whereas the *SPN* estimate fell to approximately zero (log_2_FC = −0.16, 95% CI −0.64 to 0.33, *p* = 0.52). The immune score itself hardly differed between smokers and never-smokers (mean difference −0.02 log_2_CPM), so the adjustment mainly removed sample-to-sample variation in leukocyte content, which accounted for most of the variation in *SPN* expression.

## 3 Discussion

In this study, we used 529 samples from a public dataset (GSE117860) to first perform EWAS and identify smoking related methylation CpGs in HIV positive individuals. Adjusting for age, race and cell composition, we identified 61 smoking-associated CpGs. These include 31 of the 49 CpGs reported for the same samples by Zhang et al. [2018] and the established smoking markers in *AHRR*, *F2RL3*, *GFI1* and at 2q37.1. We used the MASH cohort as a private replication cohort and performed a similar procedure. Of the 58 smoking CpGs measured in MASH, 3 differed between cocaine users and non-users among HIV^+^ participants at FDR *<* 0.1, each in the same direction as smoking, whereas none did among HIV^−^ participants. Directional concordance with smoking was likewise much stronger in HIV^+^ than in HIV^−^ participants (89.7% vs. 62.1% of CpGs). In bronchial epithelium from an independent HIV-positive cohort, none of the three annotated genes was differentially expressed by smoking after correction, whereas *GPR15*, near *CPOX*, was strongly induced.

The three cocaine-associated CpGs were selected as smoking CpGs in an independent cohort, and all three shifted in the smoking direction. cg02657160 in *CPOX*, which encodes coproporphyrinogen oxidase in the heme biosynthesis pathway, to our knowledge, has not been linked to cocaine use. By contrast, its association with smoking is among the best replicated in blood EWAS, with lower methylation in smokers, a graded current *<* former *<* never pattern, and confirmation by bisulfite pyrosequencing [Harlid et al., 2014, Tsaprouni et al., 2014, Gao et al., 2017, You et al., 2020]. In the VACS cocaine EWAS, *CPOX* was also not among the candidate mediator CpGs, which were concentrated in interferon and antiviral-response genes [Shu et al., 2020a]. The simplest explanation is therefore that cocaine users in MASH smoke more than non-users. In VACS, for example, 81.5–81.8% of cocaine users smoked, compared with 42.8–46.7% of controls [Cheng et al., 2023]. Methylation at the *AHRR* marker cg05575921 could serve as a proxy for smoking exposure in future analyses. The restriction of the signal to HIV^+^ participants may reflect a higher smoking prevalence among HIV^+^ cocaine users, an interaction between HIV infection and substance use, or limited power in the HIV^−^ groups.

The expression data argue against reading these methylation differences as altered transcription of the annotated genes. *CPOX* expression did not differ between smokers and never-smokers with HIV, and the confidence interval excludes all but small changes. This agrees with Tsaprouni et al. [2014], who found that smoking-associated methylation at *CPOX* was not linked to differences in its expression in blood. Harlid et al. [2014] proposed that smoking raises heme demand and therefore *CPOX* expression, with an accompanying change in methylation. This is biochemically plausible: cigarette smoke induces cytochrome P450 enzymes, which are hemoproteins, and smoking is a recognised trigger of acute porphyric attacks [Fu et al., 2019]. However, that mechanism would act mainly in the liver, which neither our methylation nor our expression data sampled, and neither dataset supports it. We therefore do not interpret the *CPOX* finding as evidence of altered heme biosynthesis.

Prior work instead points to cell composition, specifically *GPR15*-expressing T cells. In sorted cells, smoking-associated hypomethylation at cg02657160 was absent in granulocytes and not significant in whole blood, but present in PBMCs and largest in GPR15^+^ T cells (−15.8%); the CpG was also hypomethylated in GPR15^+^ T cells regardless of smoking status [Bauer et al., 2016]. A deconvolution meta-analysis of seven whole-blood EWAS likewise localised the cg02657160 signal to lymphoid cells [You et al., 2020]. Because smoking expands the circulating GPR15^+^ T-cell population [Bauer et al., 2016], a larger GPR15^+^ fraction in the MASH cocaine users would be expected to lower cg02657160 methylation without any change in *CPOX* regulation. MASH methylation was measured in PBMCs, the fraction in which this effect is detectable, and the reference-based cell-type estimates used in cohort 1 do not resolve the GPR15^+^ subset. Consistent with this, *GPR15* was the only one of the four genes strongly induced in the airway of smokers with HIV, and it remained so after adjustment for immune-cell content. Its own smoking CpG, cg19859270, was among our 61 smoking CpGs (Supplementary Table 1). *SPN* encodes the leukocyte surface glycoprotein CD43, and in cohort 3 its expression followed leukocyte content rather than smoking, so the methylation difference at cg06177555 may also reflect the cellular make-up of the samples. *CLDND1* showed only a small, nominal increase in smokers’ airway. Taken together, these results are more consistent with cocaine-associated differences at these CpGs arising from co-occurring smoking and its effects on blood cell composition than from cocaine acting on the annotated genes. There are several limitations. Our GSE117860 model omitted several covariates used in the original analysis (alcohol use, ART adherence, viral load, WBC count, and control-probe and residual principal components), and some inflation remained (*λ* = 1.09). Smoking in GSE117860 was self-reported. Because cocaine-use data are not released with GSE117860, the cross-cohort comparison relies on different exposures. The two cohorts were also profiled on different array versions (EPIC v1 vs. v2), whose probe mapping is not one-to-one for every probe.

## 4 Methods

### 4.1 Data

#### GSE117860

GSE117860 is the EPIC-array subset of the VACS biomarker cohort [Justice et al., 2006] and served as the replication sample of Zhang et al. [2018]. It contains 529 white-blood-cell (WBC) samples from HIV-positive male participants (current smokers = 309; non-smokers = 220; mean age 48.1 years, range 25–75), profiled on the Illumina Infinium MethylationEPIC v1 array (~850K CpGs; GPL21145). The exposure released with the series is self-reported current tobacco smoking (smoker vs. non-smoker). The submitted covariates are age, sex, race, ART adherence, WBC count, estimated cell-type proportions (CD8T, CD4T, NK, B cell, monocyte, granulocyte), 30 control-probe principal components (PCs) and 5 residual PCs.

We used the processed methylated and unmethylated signal intensities and the detection *p*-values for each sample; raw IDAT files were not used. The series contains 866,238 probes, 457,655 of which have no values in any sample. The remaining 408,583 probes equal the number of probes shared between the 450K and EPIC arrays that Zhang et al. [2018] retained for their replication analysis, indicating that the submitters released only the 450K-shared probes.

#### MASH

We used the MASH cohort to conduct a replication EWAS. Briefly, DNA from PBMCs extracted from a random sample (N=31) within the MASH cohort were analyzed using the Illumina MethylationEPIC v2.0 beadchip array. Participants were grouped by HIV serostatus and cocaine usage: (HIV^−^/cocaine^−^, HIV^−^/cocaine^+^, HIV^+^/cocaine^−^, HIV^+^/cocaine^+^). HIV status was confirmed with medical records, and all participants were virally suppressed with an average CD4 cell count of 564.44 ± 295.6 (cells/*µ*L). Cocaine use was confirmed via urine toxicology, and dichotomized as “low” (no) and “heavy” (yes).

. contains bronchial brushings from 29 people with HIV (12 current smokers and 17 never-smokers) [Lee et al., 2026]. Seven of the smokers were brushed again after a smoking-cessation programme; these follow-up libraries were excluded, and only baseline samples were analysed. Smokers were older than never-smokers (mean age 54.7 ± 8.3 vs. 45.8 ± 11.0 years) and included 4 and 10 women, respectively. Libraries were prepared with TruSeq Stranded Total RNA, aligned to GRCh38 with STAR and quantified with RSEM [Li and Dewey, 2011] against Ensembl 107; GEO provides gene-level expected counts only. Sample characteristics (smoking status, age, sex, sequencing flowcell and median transcript integrity number, TIN) were taken from the GEO series matrix.

### 4.2 Quality control

Quality control procedures based on pipelines in Lehne et al. [2015] and Shu et al. [2020b] were conducted on raw array IDAT files using the minfi R package minfi [Aryee et al., 2014], starting from the processed signal intensities, in five steps: (1) Masked probes. The probes with no values in any sample were removed. (2) Sample filter. Samples with mean detection *p* ≥ 0.05 were removed. (3) Normalization. Probes with any missing intensity were removed (none remained after step 1), and the data were normalized by stratified quantile normalization (preprocessQuantile) using recorded sex [Aryee et al., 2014]. (4) Probe filter. Probes were retained only if detection *p* < 0.01 in every sample. (5) SNP filter. Probes with a SNP at the CpG site or at the single-base extension site were removed.

### 4.3 Data Analysis

Methylation was analyzed on the M-value scale [Du et al., 2010]. For each sample and CpG, *M* = log_2_{(*β* + 10^−5^)/(1 − *β* + 10^−5^)}, where the offset avoids infinite values at *β* = 0 or 1. Each CpG was tested with a separate linear model.

#### Cohort 1 (GSE117860)

Let *M* to represent the methylation M-value of a CpG, *S* to represent current smoking (smoker vs. non-smoker), and *C_i_* to represent *k* covariates (*i* = 1, *…, k*). The model was

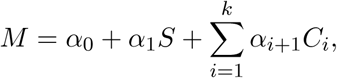

with age, race (most frequent category as reference) and the submitter-provided proportions of CD8^+^ T cells, CD4^+^ T cells, NK cells, B cells and monocytes as covariates. Granulocytes were omitted because the six proportions sum to approximately one. All 529 samples had complete covariate data. The models were fitted to all CpGs simultaneously with lmFit in limma [Ritchie et al., 2015]; we report the ordinary least-squares estimate, standard error, *t*-statistic and *p*-value of *α*_1_, which are identical to those from fitting lm to each CpG separately. As a sensitivity analysis, the model was refitted without covariates. Genomic inflation was summarised by *λ*, the median of the *χ*_1_^2^ statistics corresponding to the *p*-values divided by its expected value under the null (0.455) [Devlin and Roeder, 1999]. The original study [Zhang et al., 2018] adjusted for age, race, alcohol use, ART adherence, log_10_ viral load, WBC count, six cell-type proportions, 30 control-probe PCs and 5 residual PCs, and used a genome-wide threshold of *p <* 10^−7^.

#### Cohort 2 (MASH)

M-values were modelled with the four HIV × cocaine groups as a categorical predictor (*n* = 30, residual df = 26), with HIV^−^/cocaine^−^ as the reference:

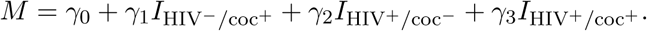

Results are reported for the three contrasts against the reference and for the two within-HIV-stratum contrasts. Within HIV^−^ participants, cocaine^+^ vs. cocaine^−^ is *γ*_1_. Within HIV^+^ participants, it is *γ*_3_ − *γ*_2_; because the model contains a single factor, 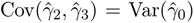, so 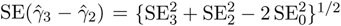 exactly, and the *t*-statistic was referred to a *t* distribution with 26 df.

#### Cohort 3 ()

RSEM expected counts were rounded to integers. Genes were retained with filterByExpr in edgeR using the design matrix [Chen et al., 2016], which left 25,075 genes, and library sizes were normalised by the trimmed mean of M-values (TMM) method [Robinson and Oshlack, 2010]. Log-CPM values were modelled with limma–voom [Law et al., 2014, Ritchie et al., 2015] with sample-level quality weights [Liu et al., 2015]:

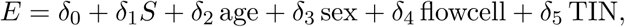

where *E* is the log-CPM of a gene and *S* is current smoking (smoker vs. never-smoker). The covariates follow Lee et al. [2026], with sex added. Models were fitted to all expressed genes, so that empirical-Bayes variance moderation used the whole transcriptome, with robust hyperparameter estimation [Phipson et al., 2016]. Inference focused on four pre-specified target genes (*CPOX*, *SPN*, *CLDND1* and *GPR15*) and five established airway smoking genes used as positive controls (*CYP1A1*, *CYP1B1*, *AHRR*, *ALDH3A1* and *NQO1*) [Spira et al., 2004]. Because *GPR15* and *SPN* are expressed mainly in leukocytes, the model was refitted with an immune-cell score, the per-sample mean log-CPM of *PTPRC*, *CD3E* and *CD2*, as an additional covariate.

#### Multiple testing

Bonferroni correction was applied over all CpGs tested in each dataset (0.05/384,677 ≈ 1.3 × 10^−7^ in GSE117860; 0.05/924,122 ≈ 5.4 × 10^−8^ in MASH), and the false discovery rate (FDR) was controlled with the Benjamini–Hochberg procedure [Benjamini and Hochberg, 1995]. For the targeted look-up of the GSE117860 smoking CpGs in MASH, BH-FDR was computed across the 58 CpGs measured in MASH, within each contrast.

#### Cross-cohort analysis

The 49 CpGs reported as epigenome-wide significant in the replication sample of Zhang et al. [2018] were matched to our results by CpG identifier. Each published CpG was classified as Bonferroni-significant, nominally significant (*p <* 0.05), not significant, or absent from our analysed set, and the direction and *t*-statistics were compared.

EPIC v2 probe identifiers in MASH were mapped to their EPIC v1 CpG names by removing the v2 suffix (e.g. _TC21, _BC21). When several v2 probes mapped to the same CpG, the first-listed probe was kept. The GSE117860 smoking CpGs were looked up in MASH and vice versa. For genome-wide concordance, we computed the Pearson correlation between the per-CpG *t*-statistics for smoking^+^ vs. smoking^−^ in GSE117860 and for cocaine^+^ vs. cocaine^−^ within HIV^+^ in MASH, over all CpGs present in both analyses.

## Supplementary

**Supplementary Table 1:** Epigenome-wide significant CpG sites for tobacco smoking in Cohort 1.

| Probe | Chr | Position | Gene | Effect (SE) | *p* | FDR | Bonferroni | Direction |
|---|---|---|---|---|---|---|---|---|
| cg05575921 | 5 | 373,378 | *AHRR* | −0.953 (0.060) | 1.12E−46 | 4.32E−41 | 4.32E−41 | − |
| cg01940273 | 2 | 233,284,934 |  | −0.346 (0.027) | 9.05E−34 | 1.74E−28 | 3.48E−28 | − |
| cg21566642 | 2 | 233,284,661 |  | −0.381 (0.032) | 2.27E−28 | 2.91E−23 | 8.74E−23 | − |
| cg18754985 | 3 | 98,237,750 | *CLDND1* | −0.191 (0.022) | 2.75E−17 | 2.65E−12 | 1.06E−11 | − |
| cg24859433 | 6 | 30,720,203 |  | −0.225 (0.026) | 7.36E−17 | 5.66E−12 | 2.83E−11 | − |
| cg09935388 | 1 | 92,947,588 | *GFI1* | −0.405 (0.048) | 1.61E−16 | 1.03E−11 | 6.18E−11 | − |
| cg15342087 | 6 | 30,720,209 |  | −0.186 (0.022) | 7.64E−16 | 4.20E−11 | 2.94E−10 | − |
| cg23771366 | 11 | 86,510,998 | *PRSS23* | −0.193 (0.024) | 4.89E−15 | 2.12E−10 | 1.88E−09 | − |
| cg19572487 | 17 | 38,476,024 | *RARA* | −0.170 (0.021) | 4.97E−15 | 2.12E−10 | 1.91E−09 | − |
| cg11660018 | 11 | 86,510,915 | *PRSS23* | −0.180 (0.023) | 1.43E−14 | 5.48E−10 | 5.48E−09 | − |
| cg03636183 | 19 | 17,000,585 | *F2RL3* | −0.314 (0.040) | 1.81E−14 | 6.15E−10 | 6.94E−09 | − |
| cg15212295 | 17 | 64,710,687 | *PRKCA* | −0.149 (0.019) | 1.92E−14 | 6.15E−10 | 7.37E−09 | − |
| cg04551776 | 5 | 393,366 | *AHRR* | −0.171 (0.022) | 2.45E−14 | 7.24E−10 | 9.41E−09 | − |
| cg25648203 | 5 | 395,444 | *AHRR* | −0.199 (0.026) | 3.40E−14 | 9.35E−10 | 1.31E−08 | − |
| cg12803068 | 7 | 45,002,919 | *MYO1G* | 0.475 (0.061) | 5.52E−14 | 1.41E−09 | 2.12E−08 | + |
| cg25189904 | 1 | 68,299,493 | *GNG12* | −0.303 (0.039) | 6.95E−14 | 1.67E−09 | 2.67E−08 | − |
| cg21161138 | 5 | 399,360 | *AHRR* | −0.180 (0.024) | 6.44E−13 | 1.46E−08 | 2.48E−07 | − |
| cg21322436 | 7 | 145,812,842 | *CNTNAP2* | −0.128 (0.017) | 8.09E−13 | 1.73E−08 | 3.11E−07 | − |
| cg00073090 | 19 | 1,265,879 |  | −0.109 (0.015) | 4.15E−12 | 8.41E−08 | 1.60E−06 | − |
| cg26703534 | 5 | 377,358 | *AHRR* | −0.170 (0.024) | 7.03E−12 | 1.35E−07 | 2.70E−06 | − |
| cg02610360 | 11 | 120,197,521 | *TMEM136* | 0.208 (0.030) | 9.19E−12 | 1.68E−07 | 3.54E−06 | + |
| cg03329539 | 2 | 233,283,329 |  | −0.146 (0.022) | 4.59E−11 | 8.03E−07 | 1.77E−05 | − |
| cg13039251 | 5 | 32,018,601 | *PDZD2* | 0.244 (0.036) | 5.23E−11 | 8.75E−07 | 2.01E−05 | + |
| cg02657160 | 3 | 98,311,063 | *CPOX* | −0.137 (0.021) | 1.06E−10 | 1.71E−06 | 4.10E−05 | − |
| cg18316974 | 1 | 92,947,035 | *GFI1* | −0.214 (0.033) | 1.92E−10 | 2.96E−06 | 7.39E−05 | − |
| cg19859270 | 3 | 98,251,294 | *GPR15* | −0.155 (0.024) | 2.64E−10 | 3.90E−06 | 1.01E−04 | − |
| cg08035323 | 2 | 9,843,525 |  | 0.255 (0.040) | 4.15E−10 | 5.92E−06 | 1.60E−04 | + |
| cg13193840 | 2 | 233,285,289 |  | −0.172 (0.028) | 1.24E−09 | 1.70E−05 | 4.77E−04 | − |
| cg27332104 | 15 | 52,386,161 |  | 0.166 (0.027) | 1.41E−09 | 1.87E−05 | 5.41E−04 | + |
| cg03450842 | 10 | 80,834,947 | *ZMIZ1* | −0.105 (0.017) | 1.87E−09 | 2.40E−05 | 7.19E−04 | − |
| cg00310412 | 15 | 74,724,918 | *SEMA7A* | −0.117 (0.019) | 2.17E−09 | 2.69E−05 | 8.34E−04 | − |
| cg26800893 | 11 | 67,184,596 | *ATPGD1* | 0.152 (0.026) | 6.59E−09 | 7.77E−05 | 2.54E−03 | + |
| cg05284742 | 14 | 93,552,128 | *ITPK1* | −0.108 (0.018) | 6.81E−09 | 7.77E−05 | 2.62E−03 | − |
| cg09109520 | 16 | 57,673,258 | *GPR56* | 0.148 (0.025) | 6.87E−09 | 7.77E−05 | 2.64E−03 | + |
| cg25949550 | 7 | 145,814,306 | *CNTNAP2* | −0.172 (0.029) | 7.43E−09 | 8.17E−05 | 2.86E−03 | − |
| cg23079012 | 2 | 8,343,710 |  | −0.237 (0.040) | 8.19E−09 | 8.62E−05 | 3.15E−03 | − |
| cg27241845 | 2 | 233,250,370 |  | −0.157 (0.027) | 8.29E−09 | 8.62E−05 | 3.19E−03 | − |
| cg16736826 | 1 | 41,951,512 | *EDN2* | −0.091 (0.016) | 1.21E−08 | 1.23E−04 | 4.66E−03 | − |
| cg06357748 | 12 | 1,025,529 | *RAD52* | 0.233 (0.040) | 1.25E−08 | 1.23E−04 | 4.81E−03 | + |
| cg14624207 | 11 | 68,142,198 | *LRP5* | −0.099 (0.017) | 1.38E−08 | 1.33E−04 | 5.31E−03 | − |
| cg11436113 | 20 | 19,191,145 |  | −0.106 (0.018) | 1.53E−08 | 1.44E−04 | 5.89E−03 | − |
| cg12876356 | 1 | 92,946,825 | *GFI1* | −0.317 (0.055) | 1.59E−08 | 1.46E−04 | 6.11E−03 | − |
| cg19089201 | 7 | 45,002,287 | *MYO1G* | 0.159 (0.028) | 1.75E−08 | 1.57E−04 | 6.73E−03 | + |
| cg10619342 | 15 | 65,369,005 | *LOC390594* | 0.153 (0.027) | 2.41E−08 | 2.11E−04 | 9.28E−03 | + |
| cg05302489 | 6 | 31,760,426 | *VARS* | 0.154 (0.027) | 2.92E−08 | 2.49E−04 | 1.12E−02 | + |
| cg19593285 | 20 | 32,267,661 | *E2F1* | −0.091 (0.016) | 3.13E−08 | 2.60E−04 | 1.20E−02 | − |
| cg03415545 | 4 | 100,274,039 | *ADH1C* | −0.103 (0.018) | 3.18E−08 | 2.60E−04 | 1.22E−02 | − |
| cg17287155 | 5 | 393,347 | *AHRR* | −0.141 (0.025) | 3.36E−08 | 2.69E−04 | 1.29E−02 | − |
| cg06803614 | 1 | 40,133,581 | *NT5C1A* | −0.096 (0.017) | 4.91E−08 | 3.85E−04 | 1.89E−02 | − |
| cg26529655 | 5 | 424,371 | *AHRR* | −0.074 (0.013) | 5.33E−08 | 4.10E−04 | 2.05E−02 | − |
| cg11902777 | 5 | 368,843 | *AHRR* | −0.143 (0.026) | 5.46E−08 | 4.12E−04 | 2.10E−02 | − |
| cg08726900 | 16 | 89,550,474 | *ANKRD11* | 0.170 (0.031) | 6.71E−08 | 4.96E−04 | 2.58E−02 | + |
| cg00574958 | 11 | 68,607,622 | *CPT1A* | 0.173 (0.032) | 7.05E−08 | 5.12E−04 | 2.71E−02 | + |
| cg06177555 | 16 | 29,678,624 | *SPN* | 0.110 (0.020) | 7.34E−08 | 5.23E−04 | 2.82E−02 | + |
| cg18335991 | 15 | 74,724,562 | *SEMA7A* | −0.102 (0.019) | 8.06E−08 | 5.64E−04 | 3.10E−02 | − |
| cg13531460 | 2 | 231,790,813 | *GPR55* | −0.097 (0.018) | 9.05E−08 | 6.21E−04 | 3.48E−02 | − |
| cg25013095 | 2 | 231,809,672 |  | −0.118 (0.022) | 9.45E−08 | 6.38E−04 | 3.64E−02 | − |
| cg26282236 | 12 | 1,025,755 | *RAD52* | 0.160 (0.030) | 9.68E−08 | 6.41E−04 | 3.72E−02 | + |
| cg01400685 | 11 | 61,598,025 | *FADS2* | −0.126 (0.023) | 9.84E−08 | 6.41E−04 | 3.78E−02 | − |
| cg16503724 | 3 | 17,130,667 | *PLCL2* | 0.124 (0.023) | 1.04E−07 | 6.69E−04 | 4.01E−02 | + |
| cg14753356 | 6 | 30,720,108 |  | −0.123 (0.023) | 1.07E−07 | 6.77E−04 | 4.13E−02 | − |

**Supplementary Table 2:** Epigenome-wide significant CpG sites for HIV infection and cocaine use in Cohort 2.

| Probe | Chr | Position | Gene | Effect (SE) | *p* | FDR | Bonferroni | Direction |
|---|---|---|---|---|---|---|---|---|
| cg12506373_TC21 | 2 | 27,217,680 |  | −0.502 (0.064) | 2.25E−08 | 1.12E−02 | 2.07E−02 | − |
| cg24823082_TC21 | X | 38,801,334 | *MID1IP1* | 1.322 (0.171) | 3.22E−08 | 1.12E−02 | 2.97E−02 | + |
| cg08287344_BC21 | 11 | 134,221,754 |  | −0.913 (0.120) | 4.63E−08 | 1.12E−02 | 4.28E−02 | − |
| cg27622994_TC21 | X | 136,353,742 |  | −0.948 (0.125) | 4.84E−08 | 1.12E−02 | 4.47E−02 | − |

**Supplementary Table 3:** Bonferroni-significant CpGs from cohort 2 examined for smoking in cohort 1.

|  |  | HIV<sup>+</sup>/cocaine<sup>+</sup> vs. HIV<sup>−</sup>/cocaine<sup>−</sup> (cohort 2) |  |  | Cocaine (HIV<sup>+</sup>, cohort 2) |  | Smoking (HIV<sup>+</sup>, cohort 1) |  |  |
| CpG | Gene | Δ*M* | *p* | Bonf. | Δ*M* | *p* | Δ*M* | *p* | FDR |
|---|---|---|---|---|---|---|---|---|---|
| cg12506373 | – | −0.502 | 2.25 × 10<sup>−8</sup> | 0.021 | −0.200 | 0.0011 | −0.010 | 0.540 | 0.725 |
| cg08287344 | – | −0.913 | 4.63 × 10<sup>−8</sup> | 0.043 | −0.003 | 0.9790 | 0.007 | 0.725 | 0.725 |

